# Temperature and ingredient digestibility reshape global nutrient pressures from alternative aquafeeds

**DOI:** 10.64898/2026.12.03.771237

**Authors:** Tormey Elizabeth Reimer, Richard S. Cottrell, Louise R. Adams, Sowdamini Sesha Prasad, Alexandra Johne, Gage Clawson, Tom Fox-Smith, Helen A. Hamilton, Chris G. Carter, Benjamin S. Halpern, Mark Adams, Manojkumar Chandraprakasham, Md Nurul Amin, Xin Zhan, Atshaya Sundararajan, Adam Yeap, Camille A. White, Julia L. Blanchard

## Abstract

Aquaculture feeds are rapidly shifting towards alternative ingredients to improve environmental sustainability. Nutrient loading is a key environmental consequence of feed use, yet assessments typically apply fixed loading coefficients despite variation in ingredient digestibilities and temperature across farming locations, both drivers of excess nutrient output. We integrate new digestibility estimates into a bioenergetic model to quantify carbon and nitrogen loading across global Atlantic salmon farming locations under three contrasting feed scenarios. Temperature strongly influenced nutrient loading regardless of feed composition, with carbon and nitrogen loading varying by up to 52.9% across the thermal range of salmon farms. Accounting for ingredient digestibility further altered nutrient-loading estimates and, at higher digestibility, reversed relative feed rankings. A marine-dominant feed consistently produced the lowest carbon and nitrogen loadings, whereas a plant-dominant feed typically produced the highest carbon loadings and an animal-dominant feed the highest nitrogen loadings; at high digestibility, the plant-dominant feed produced the highest for both. Replacing fixed nutrient-loading coefficients with spatially explicit, temperature-dependent estimates provides a more realistic basis for evaluating current and future aquafeeds.

## Introduction

Aquaculture is the dominant form of aquatic animal food production globally, and its importance for global food and nutritional security is expected to increase further ^1^. As aquaculture production expands, so too does the need to improve its environmental sustainability. Fed aquaculture is a major contributor to local nutrient loading, primarily from dissolved metabolic wastes and particulate wastes (undigested and uneaten feed) ^2^. Once settled, particulate organic wastes can drive organic enrichment in coastal environments, resulting in eutrophication, deoxygenation, and a loss of functional diversity in benthic communities ^3^. Decades of improvements in aquaculture feeds have reduced nutrient losses per unit of production via improved nutrient digestibility and assimilation, and lower feed conversion ratios (FCRs) ^4,5^. However, plant-derived ingredients are generally less digestible than marine-sourced ingredients, so their continued substitution can work against these improvements and increase nutrient loadings to the local environment ^6,7^. Evaluating the extent to which changes in feed quality and composition can serve as a primary avenue for mitigating nutrient loading has been highlighted as a critical, yet unresolved, challenge for improving the environmental sustainability of fed aquaculture.

Traditionally, aquafeeds were high in fishmeal and fish oil (FMFO) sourced primarily from whole forage fish. However, sustainability concerns and economic pressures have driven rapid diversification in feed formulations with shifts towards plant-based ingredients over the past 25 years ^4,8^, such that many modern aquafeeds now contain less than 20% marine-sourced ingredients ^9^. More recent concerns have been raised about nutritional suitability of plant-based ingredients and oils for carnivorous marine fish ^7,10,11^, as well as the sustainability of sourcing them (e.g. soybean ^12,13^). Modern feed formulations have therefore expanded to include a wider array of ingredients, including seaweeds, marine and terrestrial invertebrates, products from terrestrial livestock farming ^14–16^ and fish-processing byproducts^17^. This ongoing diversification introduces significant variability in the nutritional and environmental performance of feeds, necessitating a more rigorous assessment of how these complex formulations impact waste generation compared to conventional ingredients ^15^.

Global assessment approaches for estimating aquaculture waste emissions associated with given feed ingredients typically apply fixed waste coefficients across space and time ^18–20^. However, temperature is one of the most pervasive environmental drivers of physiological processes in fish, influencing ingestion rate, metabolism, feed conversion efficiency, and growth ^21–24^, and ultimately nutrient digestibility and excretion ^25–28^. As a result, nutrient emissions are likely to vary considerably across farming locations, under present and future climatic conditions, in ways that many existing assessment frameworks fail to capture. Given that both uneaten feed and metabolic waste contribute directly to nutrient loading of receiving environments ^3,28^, accurately accounting for temperature-driven variation in feed intake, nutrient utilisation, growth, and waste production is imperative. Where changing feeds are included, assessments typically use a single representative digestibility value per feed type ^6,29^, despite the continued rising and diversifying share of non-marine ingredients, and the large potential for variation within ingredients. Digestibility of feed ingredients differs substantially between suppliers and processing methods, and while plant-based feed ingredients have undergone considerable improvements in their nutritional and physical aspects ^11^, the scope for improvement in other ingredient categories is not as well studied. It is clear that the relative contributions of feed formulation, digestibility, and temperature-mediated physiological processes to nutrient emissions remain poorly resolved. Addressing this knowledge gap is critical for managers, farmers, and feed manufacturers seeking to improve the environmental sustainability of aquaculture feeds and farming practices.

To quantify the effects of temperature and digestibility, we link feed formulations and ingredient quality to the volume and nature of local nutrient losses using temperature-dependent fish physiology (ingestion, digestion, assimilation, and excretion) as an explicit mediator between feed composition and nutrient emissions. Atlantic salmon (*Salmo salar*) offers an ideal case-study for understanding the effects of changing ingredient digestibilities on wastes, as it is a globally-farmed species whose feeds have undergone large and well-documented changes ^5,30,31^. We first carried out a large-scale digestibility experiment spanning 14 ingredients from multiple suppliers and used these to develop three scenarios: a marine-dominant feed (MD), a plant-dominant feed (PD) and an animal-dominant feed (AD). We then used existing maps of salmon mariculture locations combined with seasonal temperature data to drive a bioenergetic model, upscaling from individual-level processes to farm-scale production (Figure 1). Using the experimental data, our model incorporates variability in the digestibility of several common and emerging feed ingredients, simulating the capacity for improved (or impaired) ingredient quality. This study provides key information on the relative influence of feed formulation, ingredient digestibility, and temperature on local nutrient emissions, offering a blueprint for how to improve the sustainability of salmon aquaculture globally.

**Figure 1:**
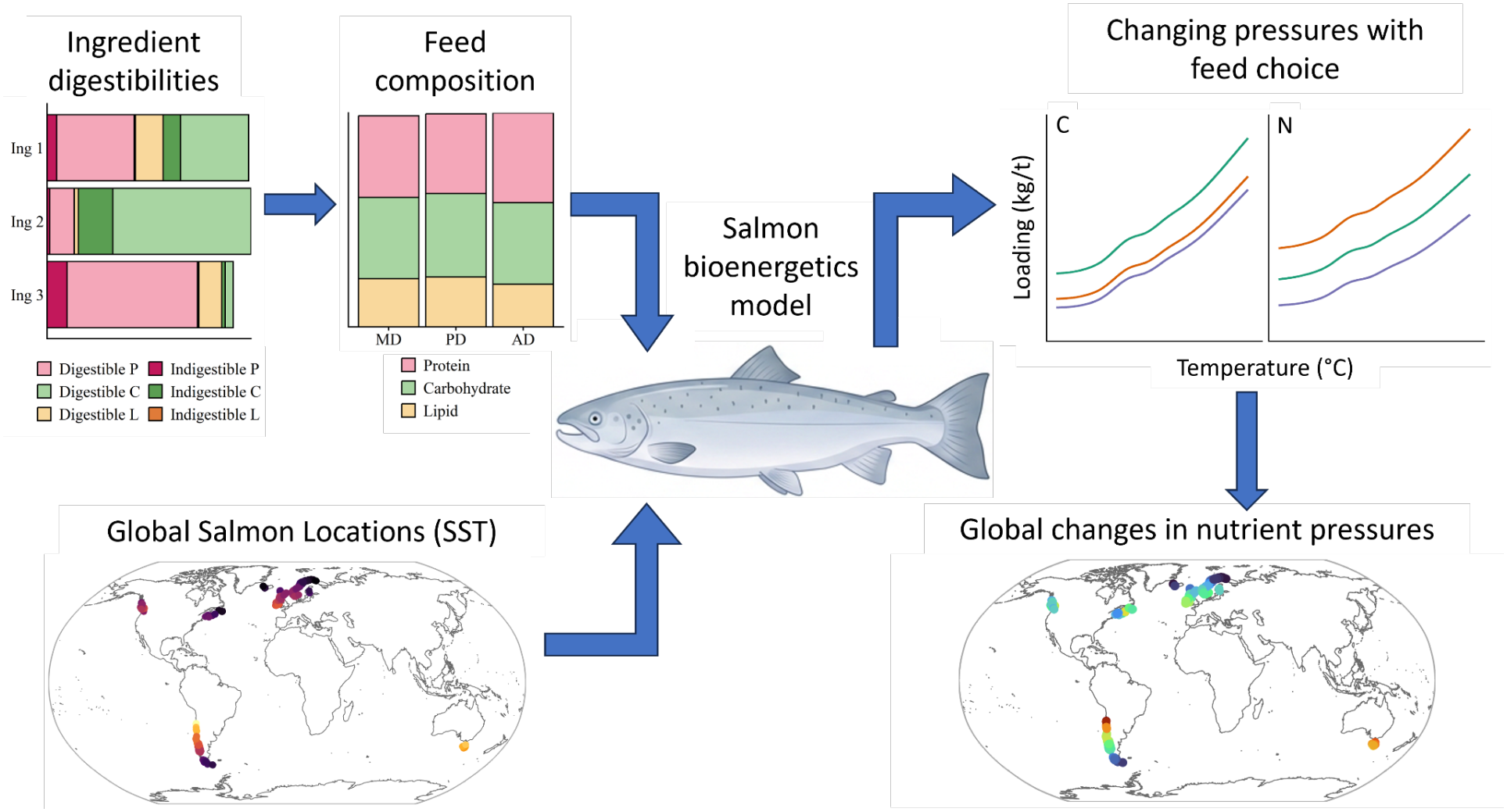
Schematic of the approach taken in this study. Ingredient digestibilities from large-scale experiments were used to develop alternate feed scenarios. These scenarios were combined with a temperature-dependent farm-scale bioenergetics model and applied to salmon farming locations globally to assess nitrogen and carbon pressures.

## Results and discussion

### Global nutrient pressure changes with different feeds

Modelled carbon and nitrogen pressures varied geographically and across different feed types. Across all locations, modelled salmon fed the marine-dominant (MD) feed (at mean digestibility) loaded between 52.9 and 80.6 kg C t^-1^ and between 6.7 and 10.2 kg N t^-1^ into the environment from faeces and uneaten feed. Higher mean farm temperatures resulted in higher loadings of both nutrients overall (Figure 2).

**Figure 2:**
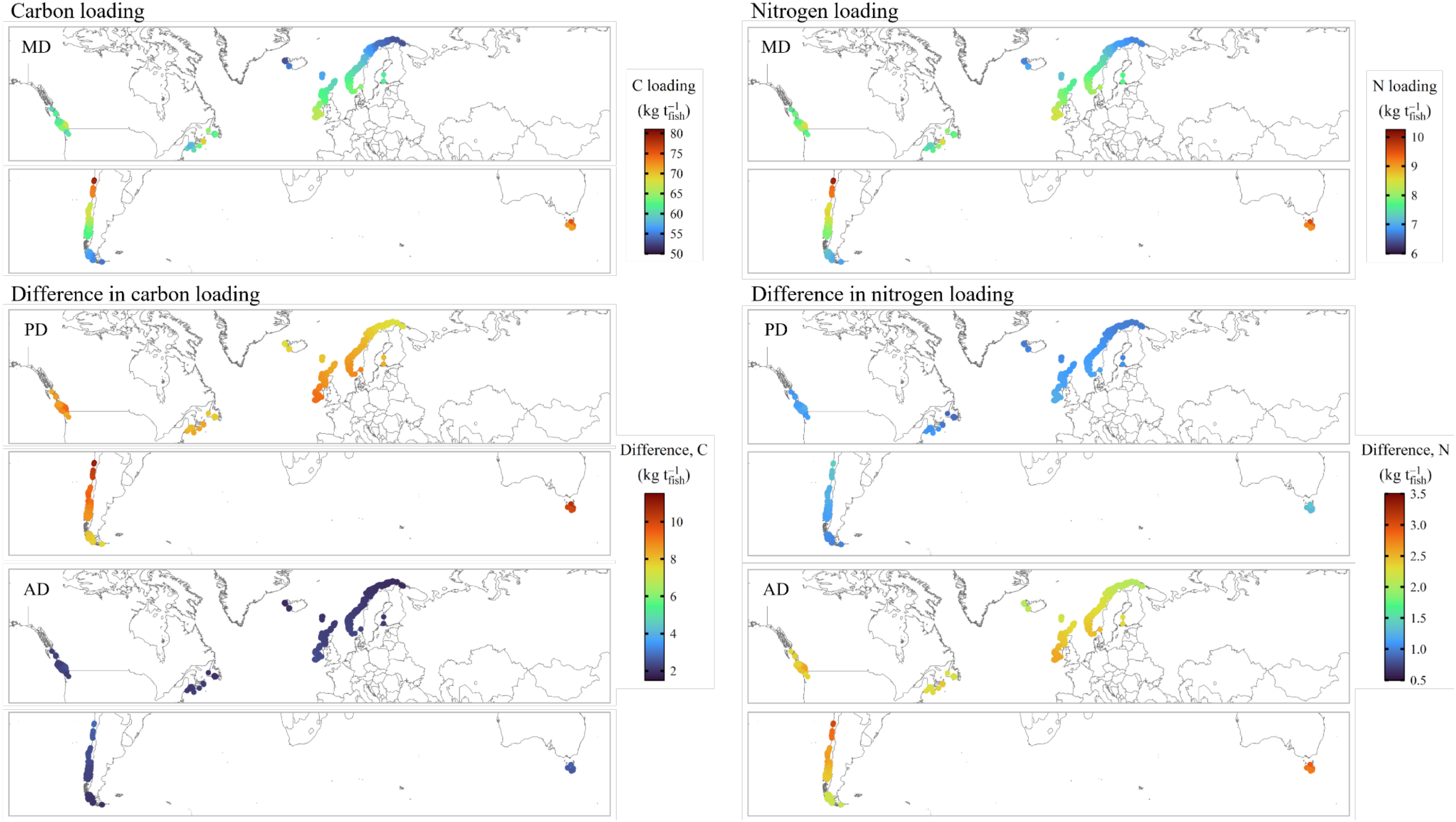
Carbon (left) and nitrogen (right) loading into the environment from faeces + uneaten feed. Top panels show the total C loading from one production cycle when fish are fed the mean digestibility variant of the MD feed, and bottom panels show the increase in loading when fish are fed the mean digestibility variants of the PD and AD feeds.

Shifting from the MD feed increased both carbon and nitrogen loadings at all locations. Mean carbon loadings increased by 14.4% when modelled fish were switched to the PD feed (from 61.4 to 69.9 kg C t⁻¹) and by 3.4% when modelled fish were switched to the AD feed (from 61.4 to 63.6 kg C t⁻¹). The increases in nitrogen loadings with changing feed were more substantial. Nitrogen loadings increased by 13.8% when modelled fish were switched to the PD feed (from 7.8 to 8.9 kg N t⁻¹) and by 29.9% when modelled fish were switched to the AD feed (from 7.8 to 10.1 kg N t⁻¹).

These relative changes in nutrient loadings due to feed loadings were consistent across locations, but the absolute differences increased with farm temperature (Figure 2). At the highest-temperature farm (in northern Chile) nutrient loadings increased by 11.3 kg C t^-1^ and 1.5 kg N t^-1^ when fish were switched from the MD to the PD feed, and by 2.5 kg C t^-1^ and 3.1 kg N t^-1^ when fish were switched from the MD to the AD feed. In comparison, at the lowest-temperature farm (in northern Iceland) nutrient loadings increased by 7.3 kg C t^-1^ and 1.0 kg N t^-1^ when fish were switched from the MD to the PD feed, and by 1.8 kg C t^-1^ and 2.0 kg N t^-1^ when fish were switched from the MD to the AD feed.

Our results emphasise that the environmental performance of feeds can vary widely across space, regardless of feed type. This is important for informing global assessments of current food system environmental footprints (including life cycle analyses), which generally assume a constant rate of carbon and nitrogen excretions per production unit of fish globally (e.g. 49 kg N t⁻¹ for particulate and dissolved wastes from salmonids ^18,19^). Our results could help provide life cycle assessments with geographically-explicit values that better capture the range of particulate waste values across the global salmon industry.

The large geographical variation in pressures within each feed type is due to the allometric scaling of carbon and nitrogen excretion (from faeces) with mean farm temperature. Simulated fish farmed at elevated temperatures had higher metabolic costs and required more feed to maintain growth and reach harvest size across the production period, consistent with observed patterns ^22^. Mean farm temperatures in this study ranged from 6.0°C at 65.7°N in Iceland to 16.6°C at 26.9°S in Chile, and the shape of each nutrients’ response to temperature remains consistent for all feeds and levels of digestibility (Table 1).

**Table 1:**
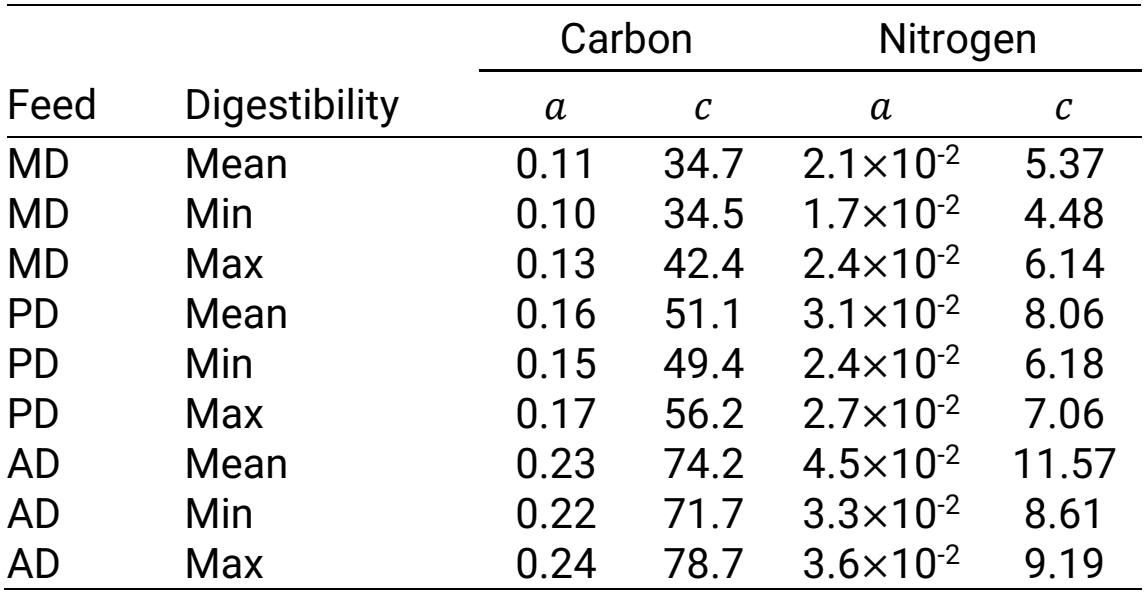
Coefficients of fitted non-linear least squares regression for nitrogen and carbon wastes with temperature. Models were fitted in the form *y* = *ax*^*b*^ + *c* where nutrient loadings (nitrogen and carbon, *y*) are in kg t^-1^ while mean farm temperature (*x*) is in °C. The exponent *b* = 1.87 is shared across all models fitted for carbon, and *b* = 1.80 is shared across all models fitted for nitrogen (Supplementary Table 3).

|  |  | Carbon |  | Nitrogen |  |
| Feed | Digestibility | *a* | *c* | *a* | *c* |
|---|---|---|---|---|---|
| MD | Mean | 0.11 | 34.7 | 2.1×10<sup>-2</sup> | 5.37 |
| MD | Min | 0.10 | 34.5 | 1.7×10<sup>-2</sup> | 4.48 |
| MD | Max | 0.13 | 42.4 | 2.4×10<sup>-2</sup> | 6.14 |
| PD | Mean | 0.16 | 51.1 | 3.1×10<sup>-2</sup> | 8.06 |
| PD | Min | 0.15 | 49.4 | 2.4×10<sup>-2</sup> | 6.18 |
| PD | Max | 0.17 | 56.2 | 2.7×10<sup>-2</sup> | 7.06 |
| AD | Mean | 0.23 | 74.2 | 4.5×10<sup>-2</sup> | 11.57 |
| AD | Min | 0.22 | 71.7 | 3.3×10<sup>-2</sup> | 8.61 |
| AD | Max | 0.24 | 78.7 | 3.6×10<sup>-2</sup> | 9.19 |

There were, however, slight differences in the magnitude of nutrient pressure responses to temperature (scaling coefficient, *a*) between the feeds and for the different nutrients (Table 1). Within each digestibility level the same pattern of carbon and nitrogen was observed across feeds: the MD feed had the lowest *a* for both nutrients, and the AD feed the highest. This shows that across farms, loadings of both carbon and nitrogen from the AD feed had the strongest increase in response to temperature.

Across digestibility levels, the patterns diverged for the two nutrients. Carbon’s *a* increased slightly but consistently with digestibility level in all feeds, and the same pattern was observed for nitrogen within the MD feed. In effect, improving a feed’s quality by increasing digestibility makes its nutrient loadings more responsive to temperature changes. But for the nitrogen within the PD and AD feeds, *a* was highest at mean digestibility. For these two feeds, improving the feed quality also means that the amount of nitrogen loaded into the environment will be less responsive to temperature increases. This suggests that further development in the digestibility of plant- and animal-sourced ingredients can more effectively improve their resulting environmental pressures in sub-optimal temperatures than marine-sourced ingredients.

The interacting effects of temperature, feed formulation, and ingredient digestibilities on nutrient waste are essential in the context of climate change. Warming will increase metabolic costs for cold-adapted species like Atlantic salmon, thus requiring more feed to reach current growth targets ^28^. Our study indicates that with temperature shifts due to climate change, nutrient pressures in current farming locations will increase regardless of aquafeed formulation, necessitating alternative mitigation strategies. The different relationships between digestibility and temperature suggest that future sustainable food production will likely necessitate expanding operations to new suitable areas ^32,33^ or moving offshore ^34,35^. Our results could help inform spatial site selection by predicting temperature-dependent nutrient pressures. This and other approaches to sustainable spatial planning can reduce the impacts of nutrient loading ^36^ however, given that this is unlikely to become a determinative factor in farm siting, prioritising adaptation via feed changes at lower latitudes would likely be most effective in reducing local nutrient pressures.

### Nutrient loading changes with feed formulation and ingredient digestibility

While both the composition of feeds and ingredient digestibility impact nutrient pressures, the changes to both nitrogen and carbon loadings due to ingredient digestibility were greater than those caused by feed formulation (Figures 3 & 4). Across all feeds, increasing ingredient digestibility reduces the amount of carbon and nitrogen loaded into the environment by reducing excreted waste.

**Figure 3:**
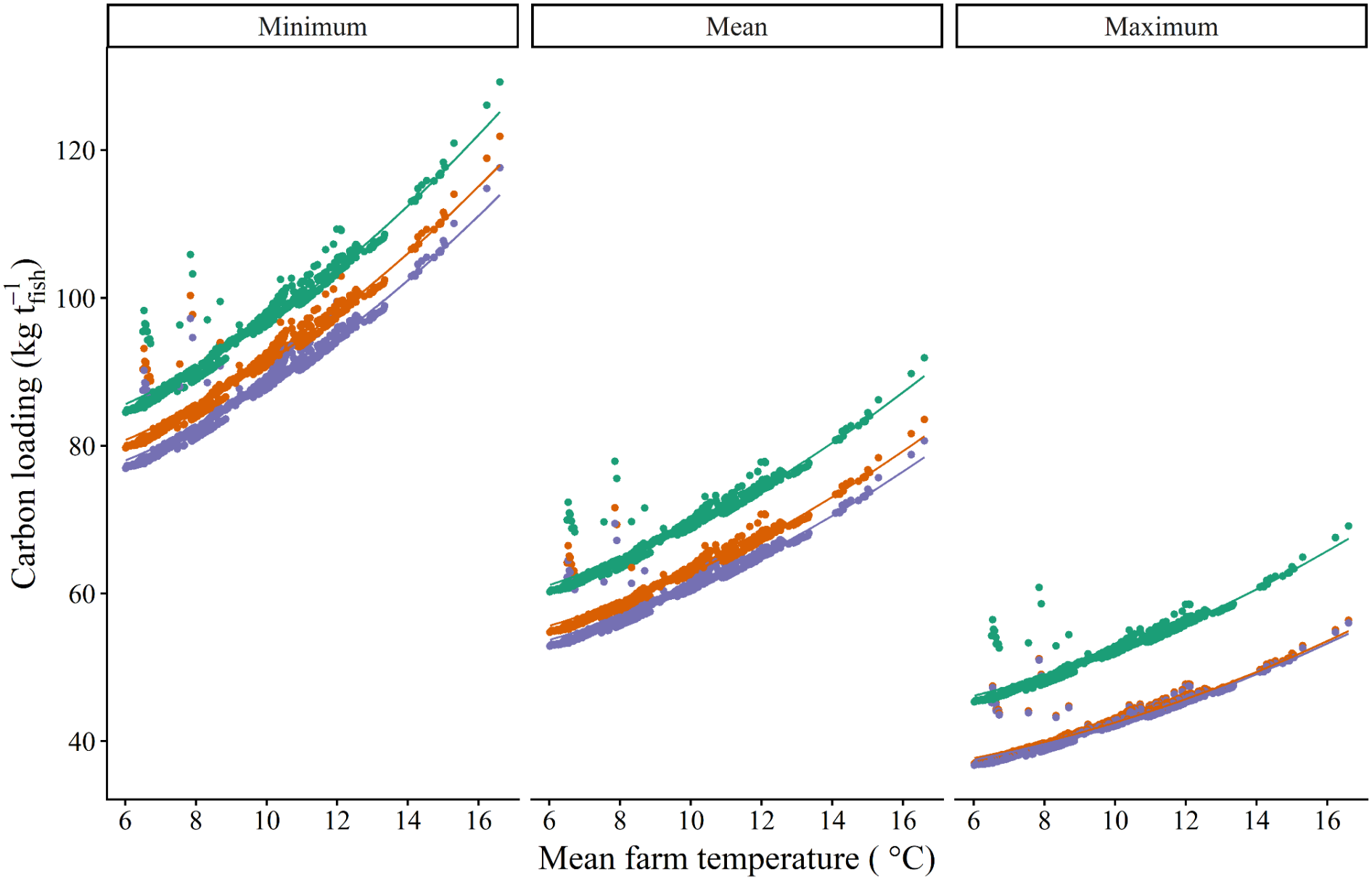
Carbon loading into the environment from faeces + uneaten feed at all farmed locations when fish were fed the MD feed (purple), the PD feed (green), or the AD feed (orange) at three different levels of ingredient digestibility. Lines were fitted using the coefficients detailed in Table 1.

Carbon loading to the environment was always lowest in the MD feed and highest in the PD feed, regardless of digestibility level (Figure 3). Changing to the AD feed from the MD feed resulted in a 3.5% increase in carbon loading at both mean and minimum digestibilities, and changing to the PD feed resulted in a 13.9% increase at mean digestibility and a 9.8% increase at minimum digestibility. However, at maximum digestibility, carbon loading to the environment by the AD feed was very similar to the MD feed (a mean of 43.1 kg t^-1^ and 42.8 kg t^-1^ respectively). The result of changing feeds was therefore very different: changing to the PD feed at maximum digestibility resulted in a 23.3% increase in carbon loading, while changing to the AD feed resulted in a 0.6% increase.

Nitrogen loading was always lowest in the MD feed, but at minimum digestibility it was highest in the PD feed while at mean and maximum digestibilities it was highest in the AD feed (Figure 4). Changing from the MD feed to the PD feed resulted in increases in nitrogen loadings similar to the changes in carbon loadings at mean (14.4%) and minimum digestibilities (6.7%), while at maximum digestibility the increase in nitrogen loading from MD to PD was greater than carbon (37.4% vs 23.3%). However, changing from the MD feed to the AD feed resulted in much larger increases in nitrogen loadings than carbon loadings, ranging from a 19.9% increase in the maximum digestibility to a 34.4% increase in the minimum digestibility. As a result, while the carbon loadings were clearly stratified by digestibility level (Figure 3) there is much more overlap in the nitrogen loadings. The AD feed at minimum digestibility loaded markedly more nitrogen into the environment than any other treatment, and the PD feed at maximum digestibility and the MD feed at mean digestibility were almost identical (Figure 4).

**Figure 4:**
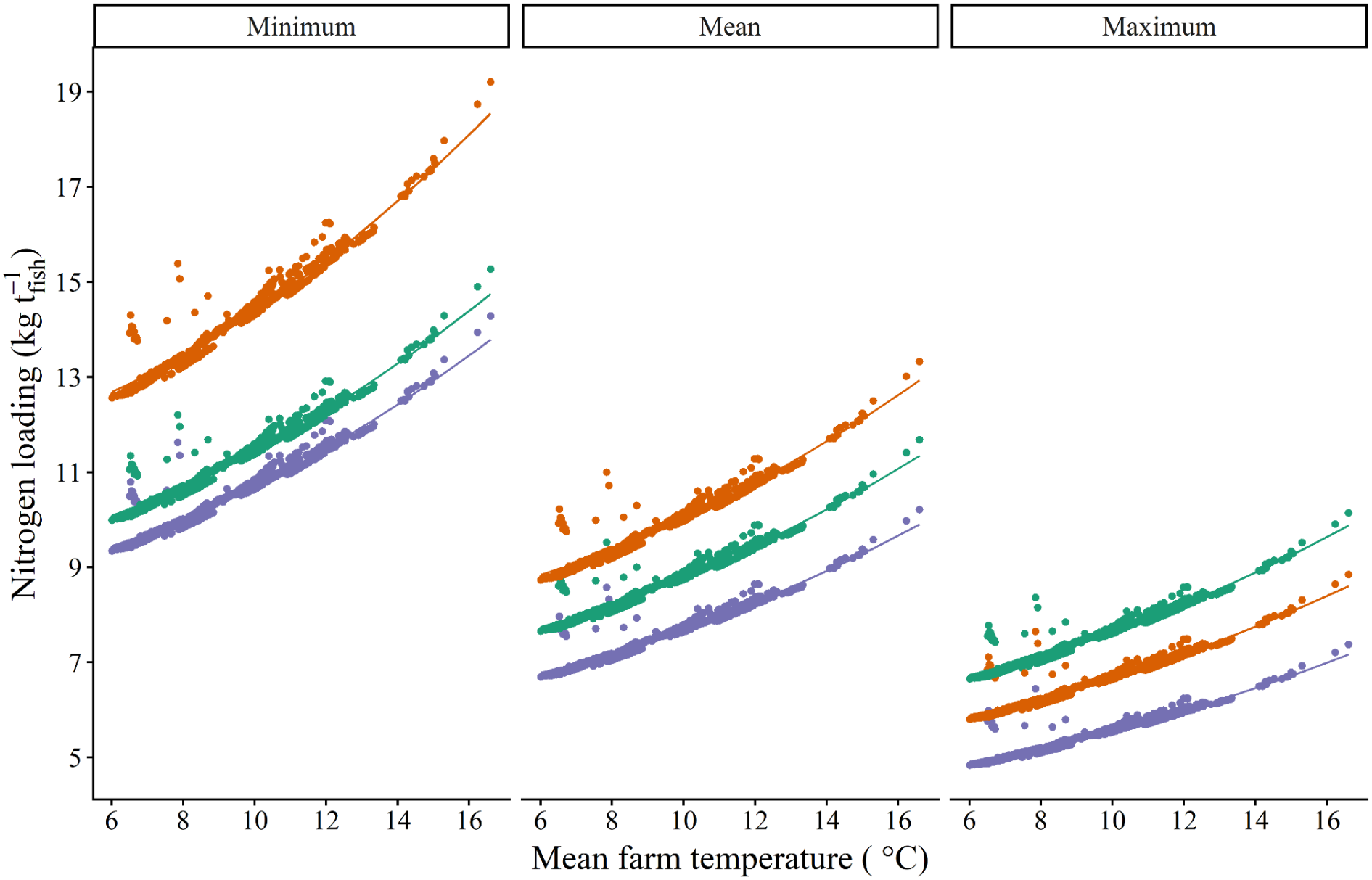
Nitrogen loading into the environment from faeces + uneaten feed at all farmed locations when fish were fed the MD feed (purple), the PD feed (green), or the AD feed (orange). Filled circles show loading at mean digestibilities, open circles show loadings at minimum and maximum digestibilities. Lines were fitted using the coefficients detailed in Table 1 for mean (solid), minimum (dotted) and maximum (dashed) digestibilities.

The feeds modelled in this analysis were designed to be isoenergetic, to provide a realistic estimate of how a feed producer would utilise their knowledge of ingredients from different sources in feed formulation. The AD feed therefore had more total protein than the MD feed (39.6 vs 35.9 g, Table 2) to compensate for its lower mean protein digestibility (85.5% vs 87.9%). Under these constraints the AD feed loaded the most nitrogen into the local environment of the three feeds at both mean and minimum digestibility, but at maximum digestibility loaded less nitrogen than the PD feed.

**Table 2:**
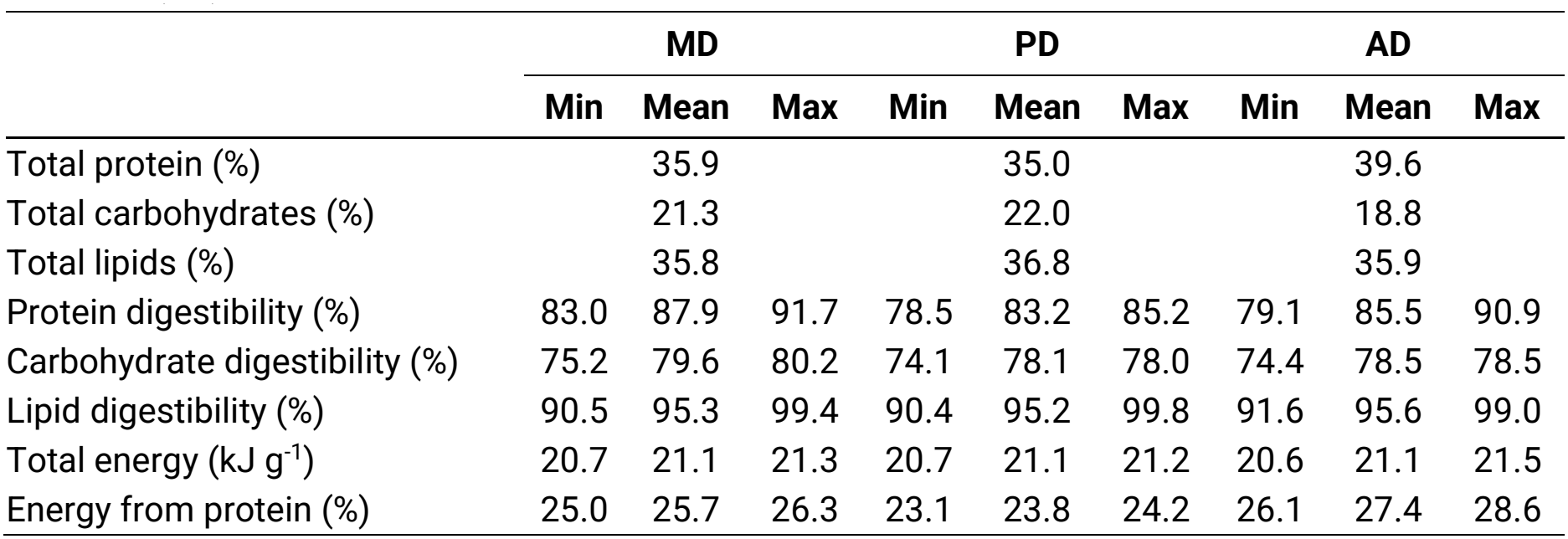
Macronutrient composition of the marine-dominant (MD), plant-dominant (PD) and animal-dominant (AD) feeds used in this analysis and their apparent digestibility variants.

|  | **MD** |  |  | **PD** |  |  | **AD** |  |  |
|  | **Min** | **Mean** | **Max** | **Min** | **Mean** | **Max** | **Min** | **Mean** | **Max** |
|---|---|---|---|---|---|---|---|---|---|
| Total protein (%) |  | 35.9 |  |  | 35.0 |  |  | 39.6 |  |
| Total carbohydrates (%) |  | 21.3 |  |  | 22.0 |  |  | 18.8 |  |
| Total lipids (%) |  | 35.8 |  |  | 36.8 |  |  | 35.9 |  |
| Protein digestibility (%) | 83.0 | 87.9 | 91.7 | 78.5 | 83.2 | 85.2 | 79.1 | 85.5 | 90.9 |
| Carbohydrate digestibility (%) | 75.2 | 79.6 | 80.2 | 74.1 | 78.1 | 78.0 | 74.4 | 78.5 | 78.5 |
| Lipid digestibility (%) | 90.5 | 95.3 | 99.4 | 90.4 | 95.2 | 99.8 | 91.6 | 95.6 | 99.0 |
| Total energy (kJ g<sup>-1</sup>) | 20.7 | 21.1 | 21.3 | 20.7 | 21.1 | 21.2 | 20.6 | 21.1 | 21.5 |
| Energy from protein (%) | 25.0 | 25.7 | 26.3 | 23.1 | 23.8 | 24.2 | 26.1 | 27.4 | 28.6 |

Across all farm locations, the differences in nutrient pressures between feeds were almost entirely attributable to changes in the amount and composition of excreted faeces rather than to uneaten feed. Faecal nutrient waste accounted for 75.1% (MD), 77.8% (PD) and 76% (AD) of carbon, and for 79.4% (MD), 84.3% (PD) and 82.3% (AD) of nitrogen. This highlights the importance of considering the digestibility of feeds as a primary factor in their sustainability. The AD feed showed the greatest variation in nitrogen loading across its digestibility range, reflecting the high variability in the apparent digestibility of protein in terrestrial animal-sourced ingredients. Nitrogen loading decreased by 33.4% from mean to maximum digestibility for the AD feed, compared with 27.6% for the MD feed and only 13.0% for the PD feed. Improvements in the digestibility of PD ingredients therefore had the smallest scope to reduce nitrogen loading. Continued improvements in the processing of terrestrial animal ingredients could therefore make the AD feed a lower-impact option for nitrogen at the farm scale than current feed formulations.

More broadly, changes in the ingredient digestibilities within feeds produced differences in nutrient pressures that exceeded the differences among feed types (Figures 3 & 4). Mitigation strategies including targeting improved digestibility of ingredients are used in aquaculture, including for coping with changes in temperature ^37^. These results emphasise the scope for improvement within any of the feed types, and at any location and temperature, that may be achieved by continuing to develop high-quality aquafeed ingredients.

## Conclusion

Increasing use of alternative ingredients to FMFO in aquafeeds necessitates comprehensive accounting of the total environmental cost of these ingredients. Our results show that local carbon and nitrogen pressures vary substantially across space, with temperature as a major driver, followed by feed composition and the digestibility of ingredients. The impact of temperature on nutrient pressures is particularly important, as aquaculture continues to expand into new production regions where the pressures associated with a given feed may differ from those in current production locations. However, ingredient digestibility is a potential avenue for the mitigation of nutrient loadings. Our results show that differences in ingredient quality can exert a larger influence on nutrient pressures than changes to feed formulation, suggesting that how an ingredient is processed may matter as much as which ingredient is used. By integrating digestibility data into our modelling framework, we provide a means of testing the nutrient pressures arising from different feeds at any location.

Our results and approach have direct implications for how the sustainability of aquafeeds is currently assessed at scale. Global LCAs typically model local nutrient effluents using a single value per farm (e.g. ^18,19,38^), often inherited from earlier work ^39^, and where more detailed measurement or estimation is undertaken it is usually done at the farm scale and then reused (e.g. farm-scale measurements from France ^40^ have been transposed to China ^41^). Our results suggest that effluent values are not straightforwardly transposable between locations and that explicitly incorporating the effect of temperature would allow regionally-appropriate values to be supplied to LCAs, which is especially valuable in data-poor regions such as developing countries ^42^. The growth model used here accounts only for effluents of particulate carbon and nitrogen, but a comparable bioenergetics approach could be applied to other nutrients, such as phosphorus, and to dissolved nitrogenous waste, given that ammonia excretion in salmon also increases with temperature ^27^. Similarly, the framework employed here could be applied to other pressures where feed intake, assimilation, and temperature interact, such as for dissolved oxygen ^43,44^.

Feed digestibility, by contrast, has been incorporated into some local-scale assessments via nutrient budgets (e.g. ^40^). Comparisons between different aquafeeds at individual farms shows that low-FMFO diets have higher eutrophication potential than “standard” diets ^6^, consistent with the higher carbon and nitrogen loadings reported here. These comparisons will only become more valuable as feed formulations continue to diversify, and our approach offers a way to upscale them and add the regional effects of temperature. Given that salmon feeds in particular are produced by only a handful of companies whose products are in use worldwide, performing such comparisons at the global scale is essential. The ingredient digestibility values reported here also highlight a wide scope for improvement, particularly among terrestrial animal-derived ingredients. Our results show that the differences in nutrient pressures resulting from changes in ingredient digestibility were far greater than those arising from temperature or feed formulation, suggesting that improvements in ingredient digestibility and assimilation efficiency should be a priority for industry research. Any such improvements, however, will need to be weighed against the broader trade-offs that these feed ingredients entail, including those arising within the wider food system ^45^, and changes in nutrient pressure should be considered alongside the biodiversity impacts of sourcing ingredients from land-based crops ^12,13^.

This study adapted an existing bioenergetics model that required minimal modifications to incorporate the digestibility of different ingredients ^46^, but a similar approach could also be taken with a different upscaleable individual or farm-scale model. For example, nutritional demand (stoichiometry) rather than apparent digestibility could be used to apportion feed components to metabolism, growth and waste ^47^. This approach would allow testing of more extreme feed formulations, such as those containing the many novel feed ingredients currently being considered for aquafeeds: single-cell-proteins ^48^, microalgae ^49^, and insect meals ^50^. Other potential effects such as the metabolic penalties associated with utilisation of protein for energy in carbohydrate-limited diets ^47^ and the potential nutritional consequences of replacing fish oil with plant-based oils ^51^ could be more fully assessed by the use of different models in combination with the bioenergetic approach taken here. The model used here includes temperature-induced cessation of feeding, which increases the amount of uneaten feed at sub-optimal temperatures ^22,28^, but future improvements could also account for the effects of temperature on nutrient digestibility ^52^ and ingredient palatability ^53^.

Applying the model and digestibility dataset provided here under projected temperature increases could extend the approach towards climate change risk assessment. Industry research is ongoing into temperature-resilient feed formulations to improve growth ^37^, but achieving sustainable aquafeed formulation requires comprehensive assessment of the total environmental cost to avoid the possibility of substituting one ingredient for another with greater impacts in other areas ^54^. The systems supplying alternative ingredients also face climate exposure: land suitability and the resilience and productivity of terrestrial crops will shift ^18^, with consequences for the availability and biodiversity cost of alternative ingredients to fishmeal and fish oil ^12,13^. A move toward more crop-based formulations increases the overlap between aquaculture and terrestrial livestock industries in their reliance on shared inputs, raising the potential for resource competition ^2,45^. Taken together, these considerations will contribute to integrated assessments of feed sustainability and environmental impact across the supply chain and into the future.

## Methods

### Apparent digestibility of ingredients

Apparent digestibility was measured in 60 novel proteins across nine experiments. Three populations of marine Atlantic salmon were fed industry representative feeds containing 30% novel ingredients, following established indirect digestibility techniques ^55,56^. Nutrient digestibility was calculated (Supplementary Table 2) and used to construct model feed scenarios. For a full description of experimental methods see Supplementary Materials.

### Modelled feeds

Three isoenergetic feeds were formulated in collaboration with BioMar for this analysis: a marine-dominant feed (MD), a plant-dominant feed (PD), and an animal-dominant feed (AD) (Table 3). The plant-dominant feed is most representative of a contemporary commercial feed for Atlantic salmon^31^. Approximately 16.4%, 16.9% and 45.4% of the MD, PD and AD feeds respectively used protein and lipid digestibility values from the current study, with the mean digestibility values for the remaining ingredients sourced from existing literature for salmonids. The experimental data indicated that minimum and maximum digestibilities were on average 92.8% and 105.8% that of mean digestibility for each ingredient (Supplementary Table 2). Ingredients without experimental data were therefore given minimum and maximum digestibility values 95% and 105% of their mean digestibility values. Modelled fish were fed the same feed for the entire modelled period, which represented the ocean grow-out phase of Atlantic salmon.

**Table 3:** Feed formulations driving modelled scenarios, representing marine-dominant (MD), plant-dominant (PD) and animal-dominant (AD) feeds. Microingredients include vitamin and mineral mixes and were assumed to have no macronutrient value in this analysis. *See ^12^ for details of the proportion of fishmeal and oil derived from fisheries byproducts (trimmings).

| **Category** | **Ingredient** | **MD (%)** | **PD (%)** | **AD (%)** |
|---|---|---|---|---|
| Marine | Fishmeal (forage)* | 22.5 | 3.6 | 4.5 |
|  | Fishmeal (trimmings)* | 7.5 | 1.2 | 1.5 |
|  | Fish oil (forage)* | 5.8 | 2.9 | 4.9 |
|  | Fish oil (trimmings)* | 1.9 | 1.0 | 1.6 |
|  | Krill meal | 10.0 | 1.6 | 2.0 |
| Animal | Feather meal | 2.7 |  | 1.8 |
|  | Hemoglobin powder |  |  | 2.0 |
|  | Meat and bone meal |  |  | 10.7 |
|  | Poultry meal | 3.8 |  | 26.8 |
|  | Poultry oil |  |  | 10.7 |
|  | Poultry protein concentrate |  |  | 4.8 |
| Plant | Canola oil | 23.6 | 29.6 | 11.1 |
|  | Guar meal |  | 14.7 |  |
|  | Lupine meal, dehulled |  | 1.4 |  |
|  | Pea protein concentrate |  | 2.3 |  |
|  | Soy protein concentrate |  | 14.7 |  |
|  | Wheat | 20.9 | 10.4 | 13.3 |
|  | Wheat gluten |  | 8.6 |  |
| Other | Algal oil |  | 4.1 | 2.7 |
|  | Amino acids | 0.3 | 2.2 | 0.3 |
|  | Microingredients | 1.1 | 1.7 | 1.2 |

Each of the three feeds were tested using mean, minimum and maximum ingredient digestibility values to simulate differing ingredient quality (Supplementary Table 2). Where possible, digestibility means and ranges for ingredient proteins and lipids were derived from experimental data. The “mean” digestibility variants represent the current state of ingredients used in aquafeeds.

At mean digestibility, feed provided per modelled biomass of salmon was very similar between feeds but highly variable across farms (932.5 kg t^-1^ ± 336.6 SD). Minimising ingredient digestibility increased total feed requirements by approximately 5.3% across all feed (5.3%, 5.2%, and 5.5% for MD, PD and AD respectively), and maximising digestibility reduced total feed requirements by approximately 3.6% (3.5%, 3.2%, and 3.9% kg t^-1^ for MD, PD and AD respectively).

### Description of the bioenergetic model

We adapted the methods of the RAC bioenergetic model ^46^ to simulate farm-scale production for Atlantic salmon and the resultant nutrient waste. The model simulates growth at an individual level, calculating the change in individual weight through time using Equation 1, where *w* = wet weight (g), *t* = time (d), *A* = the anabolic rate (J d^-1^), *C* = the catabolic rate (J d^-1^), and *ɛ* = the energy density of body tissues (J g^-1^).

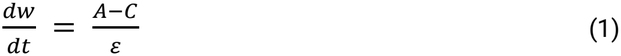

Individual models were upscaled using Monte-Carlo simulations to simulate size structure in a farmed population. Size differences were achieved through different initial starting weights and maximum ingestion rates. All farms were a harvest population assigned using each farm’s mean individual harvest weight and the total production reported by their country and fishing region. These populations were then back-calculated using a fixed mortality rate to create a population timeseries simulating stocking, harvesting, and natural mortality.

Several modifications were made to adapt the model for comparing experimental feeds. Whole-feed assimilation coefficients for protein, lipid and carbohydrate have been replaced with ingredient-specific digestibility coefficients for the three macronutrients. Relative feeding rate was determined daily using a modified Sharpe-Schoolfield temperature function that produces a unimodal thermal response (Equation 2), where *T*_*o*_ and *T*_*a*_ are the optimum and maximum feeding temperature of salmon, *β* is a shape coefficient, and *T*_*c*_ is the farm temperature.

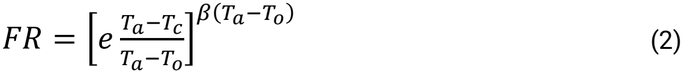

Feeding rate was additionally set to 0 when farm temperature ≤ minimum feeding temperature *T*_*i*_. Food provision rate was calculated as *FR* × (1 + *F*′), where *F*′ is an overfeeding constant drawn from a normal distribution using species-specific mean and standard deviation overprovision of feed parameters (<u>*F*</u> and *ΔF*, Table 4). The model was tested for its sensitivity to changes in all species parameters (Supplementary Figure 3).

**Table 4:**
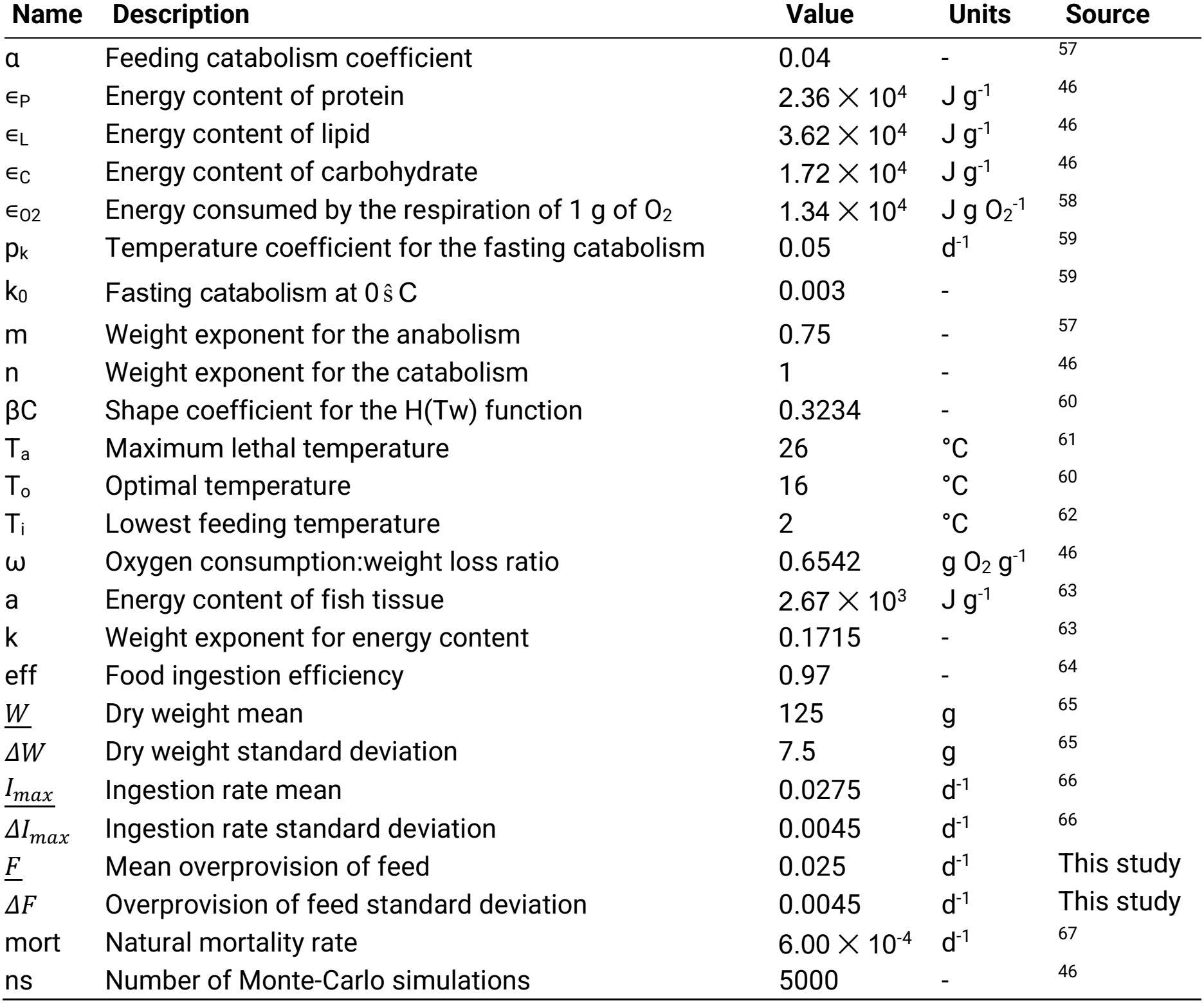
Parameter values used to model the growth of farmed Atlantic salmon. Parameters related to overprovision of feed were calibrated in this study to achieve a realistic level of uneaten feed loss.

| **Name** | **Description** | **Value** | **Units** | **Source** |
|---|---|---|---|---|
| α | Feeding catabolism coefficient | 0.04 | - | <sup>57</sup> |
| ϵ<sub>P</sub> | Energy content of protein | 2.36 × 10<sup>4</sup> | J g<sup>-1</sup> | <sup>46</sup> |
| ϵ<sub>L</sub> | Energy content of lipid | 3.62 × 10<sup>4</sup> | J g<sup>-1</sup> | <sup>46</sup> |
| ϵ<sub>C</sub> | Energy content of carbohydrate | 1.72 × 10<sup>4</sup> | J g<sup>-1</sup> | <sup>46</sup> |
| ϵ<sub>O2</sub> | Energy consumed by the respiration of 1 g of O<sub>2</sub> | 1.34 × 10<sup>4</sup> | J g O<sub>2</sub><sup>-1</sup> | <sup>58</sup> |
| p<sub>k</sub> | Temperature coefficient for the fasting catabolism | 0.05 | d<sup>-1</sup> | <sup>59</sup> |
| k<sub>0</sub> | Fasting catabolism at 0 ŝ C | 0.003 | - | <sup>59</sup> |
| m | Weight exponent for the anabolism | 0.75 | - | <sup>57</sup> |
| n | Weight exponent for the catabolism | 1 | - | <sup>46</sup> |
| βC | Shape coefficient for the H(Tw) function | 0.3234 | - | <sup>60</sup> |
| T<sub>a</sub> | Maximum lethal temperature | 26 | °C | <sup>61</sup> |
| T<sub>o</sub> | Optimal temperature | 16 | °C | <sup>60</sup> |
| T<sub>i</sub> | Lowest feeding temperature | 2 | °C | <sup>62</sup> |
| ω | Oxygen consumption:weight loss ratio | 0.6542 | g O<sub>2</sub> g<sup>-1</sup> | <sup>46</sup> |
| a | Energy content of fish tissue | 2.67 × 10<sup>3</sup> | J g<sup>-1</sup> | <sup>63</sup> |
| k | Weight exponent for energy content | 0.1715 | - | <sup>63</sup> |
| eff | Food ingestion efficiency | 0.97 | - | <sup>64</sup> |
| $\underline{W}$ | Dry weight mean | 125 | g | <sup>65</sup> |
| *ΔW* | Dry weight standard deviation | 7.5 | g | <sup>65</sup> |
| $\underline{I_{max}}$ | Ingestion rate mean | 0.0275 | d<sup>-1</sup> | <sup>66</sup> |
| *ΔI<sub>max</sub>* | Ingestion rate standard deviation | 0.0045 | d<sup>-1</sup> | <sup>66</sup> |
| $\underline{F}$ | Mean overprovision of feed | 0.025 | d<sup>-1</sup> | This study |
| *ΔF* | Overprovision of feed standard deviation | 0.0045 | d<sup>-1</sup> | This study |
| mort | Natural mortality rate | 6.00 × 10<sup>-4</sup> | d<sup>-1</sup> | <sup>67</sup> |
| ns | Number of Monte-Carlo simulations | 5000 | - | <sup>46</sup> |

### Farm and production data

SST data were sourced from NASA’s GHRSST Level 4 MUR 0.25deg Global Foundation Sea Surface Temperature Analysis ^68^ and averaged over years 2010-2019 to create a “typical year” at each of the salmon farm sites globally ^69^. Farms with an annual mean temperature below 6°C were excluded (n = 4) and the total number of farms included was 2750. Mean daily temperatures at the included farms ranged from 6°C to 16.6°C, with an overall mean of 10.2°C (± 1.76°C SD).

Production data for Atlantic salmon were sourced from FishStat ^70^ and averaged over production years 2015-2019. Modelled salmon were initialised in Spring (day of year 121 in the northern hemisphere, 274 in the southern hemisphere) and grown for 548 days ^71^. The mean harvest size of modelled fish in each farm ranged from 1.4–5.7 kg, with a mean of 3.6 kg (Supplementary Figure 1). Differences between modelled farm production and data were up to ±3.2% at each farm and not correlated with location, mean farm temperature, or total tonnage produced.

### Statistical analysis and code availability

The relationships between mean farm temperature and nutrient loadings (nitrogen and carbon) were fitted to an allometric model (*y* = *ax*^*b*^ + *c*). Four nested variants of each nutrient model were fitted by non-linear least squares where the parameters *a*, *b*, and *c* were allowed to vary across feed × digestibility level. Nested models were compared using hierarchical ANOVA (F tests) and Akaike information criterion (AIC) to balance model fit and complexity. For both nitrogen and carbon, the model with group-specific scale and intercept (*a* and *c*) but a shared exponent (*b*) provided the best balance of fit and model complexity (Supplementary Table 3). The shared exponent *b* was therefore used to calculate a scaled temperature covariate for use in subsequent mixed-effects analyses.

Mixed-effects models were fitted to the per-biomass carbon and nitrogen loadings to apportion variance between fixed effects (feed × digestibility, scaled temperature), random effects (farm ID), and residuals (individual fish). For carbon loading, feed and digestibility together accounted for 95.5% of the variance and temperature accounted for 4.2% (marginal R² = 0.997), while between-farm random effects accounted for 0.3%. For nitrogen loading, feed and digestibility together accounted for 95.1% of the variance and temperature accounted for 4.6% (marginal R² = 0.997), while between-farm random effects accounted for 0.2% (Supplementary Table 4).

All analysis was conducted in R version 4.4.3 “Trophy Case” ^72^. All code required to run the analysis and generate figures is available at https://github.com/Sustainable-Aquafeeds-Project/local_to_global_mariculture_modelling. Major packages used include rnaturalearth v1.1.0 ^73^, terra v1.8.60 ^74^, lme4 v2.0.1 ^75^ and the tidyverse ^76^. For a full list of R packages used, see the project lockfile.

## Acknowledgements

This work was supported by the Australian Research Council Linkage Project LP200100404 “Optimising aquafeeds to support ecosystem-based management”. G.C. received support through an Australian Research Training Program Scholarship and the UTAS-CSIRO Quantitative Marine Science Program. B.S.H. received support from the Zegar Family Foundation. J.L.B. received support from Australian Research Council Future Fellowship “Bridging the land–sea divide to ensure food security under climate change”. The authors acknowledge Beth Penrose, John Bowman, Scott Hadley, Duncan Cameron, and Catriona MacLeod for their contributions to the project through workshop participation.

## Conflicts of Interest

The authors acknowledge a relationship with Biomar Group via their role as industry partners on Australian Research Council Linkage Project LP200100404. The experimental ingredient digestibility portion of this work was co-funded by Skretting via the Blue Economy Cooperative Research Centre, supported under the Australian Government’s CRC Program, grant number CRC-20180101. T.F-S. and H.A.H. acknowledge employment with Biomar Group.

## CRediT authorship contribution statement

T.R. - Contributed to study conceptualization, methodology, data curation, analysis, interpretation and visualisation, manuscript drafting and editing.

R.S.C. - Contributed to study conceptualization, methodology, and data curation.

L.R.A. - Contributed to study conceptualization, methodology, data curation and analysis, manuscript drafting and editing.

S.S.P. - Contributed to study conceptualization, data curation, manuscript drafting and editing.

A.J. - Contributed to study conceptualization, data curation, manuscript drafting and editing.

G.C. - Contributed to study conceptualization, methodology, and manuscript editing.

T.F-S. - Contributed to study conceptualization, and data curation.

H.A.H. - Contributed to study conceptualization, and data curation.

C.G.C. - Contributed to study conceptualization, and manuscript editing.

B.S.H. - Contributed to study conceptualization, methodology, and manuscript editing.

M.A. - Contributed to experiment design, animal management, and refinement of experiments for data accuracy.

M.C. - Contributed to data analysis and manuscript editing.

M.N.A. - Contributed to experimental daily operations, data collection and manuscript editing.

X.Z. - Contributed to experimental daily operations, sample prep, ICPMS prep, data collection and collation, manuscript drafting and editing.

A.T. - Contributed to data analysis and manuscript editing.

A.Y. - Contributed to experimental methods, data collation and manuscript editing.

C.A.W. - Contributed to study conceptualization and methodology.

J.L.B. - Contributed to study conceptualization, methodology, interpretation, and manuscript drafting and editing.

## Use of generative AI in manuscript preparation

During the preparation of this manuscript the authors used Claude Opus 4.8 to analyse sentence and paragraph structure and flow. The authors then reviewed and edited the content as needed. The authors take full responsibility for the content of the published article.

## Ethics statement

All experiments were performed in accordance with conditions approved by the Animal Ethics Committee of the University of Tasmania (A0028225).

## Notes

https://github.com/Sustainable-Aquafeeds-Project/local_to_global_mariculture_modelling

