## Supplementary data and figures for "Temperature and ingredient digestibility reshape global nutrient pressures from alternative aquafeeds"



PREPRINT

### Details of digestibility experimental methods

#### Experimental feed and ingredients

The reference feed was a representative commercial formulation containing 0.1% yttrium oxide as an inert digestibility marker supplied by Biomar (Australia), mixed with additional water and oil to form a dough and screw-pressed using a Californian pellet mill through a 3 mm diameter die. The wet feed pellets were air dried at 25 °C for 12 h to below 10% moisture. The same mash formulation was pelleted on a commercial scale extruder (Clextral twin-screw, Biomar). Sixty ingredients were tested in the present study (Supplementary Table 1). Experimental feed and Ingredient digestibility were assessed on diet-substitution basis by replacing 30% of a reference mash with one of the test ingredients [1,2].

Supplementary Table 1: Raw material formulation of the Reference and Test feeds.

| | Reference mash (g $kg^{-1}$) | Test feed (g $kg^{-1}$) |
| --- | --- | --- |
| Test ingredient | | 300 |
| Fish Meal, AUS Mackerel 70% | 649.4 | 454.6 |
| Wheat Gluten 80 | 104.8 | 73.4 |
| Wheat | 96.5 | 67.6 |
| Native potato starch | 20.0 | 14.0 |
| Fish oil | 95.2 | 66.6 |
| Vitamin premix | 5.1 | 3.6 |
| Antioxidant | 1.0 | 0.7 |
| Faecal Binder | 2.0 | 1.4 |
| Canola oil, non GMO | 25.0 | 17.5 |
| Yttrium | 1 | 0.7 |

#### Fish husbandry

Atlantic salmon (*Salmo salar*) smolt were maintained in the Aquaculture Centre at Institute for Marine and Antarctic Studies, University of Tasmania, Australia approved by the Animal Ethics Committee of the University of Tasmania (A0028225). Experimental salmon size ranged from 200 to 500 g throughout the experiment, three batches of salmon were sourced, habituated and divided into nine sub-trials with three sub-trials per batch to test experimental feed and ingredient digestibility.

Salmon were sourced from Meadowbank Hatchery, Huon Aquaculture (Tasmania, Australia) during the study. Prior to experiments, salmon were habituated in 5000 L tanks for 4 weeks fed with commercial diet Orbit 3 mm or 4.5 mm (Biomar, Australia) according to salmon sizes. For each sub-trial, salmon were held in 24 × 500 L tanks (stock density, 6 kg $tank^{-1}$) with a recirculating aquaculture system (RAS) supplied with freshwater and 24-h photoperiod. Salmon were acclimatised to the experimental system for two weeks (reference feed) at the start of each sub-trial, then underwent a two-week digestibility experimental period delivering test feeds.

At the end of each sub-trial, all salmon were anaesthetised (15 mg $L^{-1}$, AQUI-S®) for benchmarking and faecal stripping. Faecal collections were taken at 8 h after meal by gently hand stripping a single 1 cm section at the distal end of the hindgut immediate to the anus. Faecal samples were pooled on a per tank basis. Faecal samples were immediately frozen on dry ice after collection, then freeze dried and stored at -20°C until further analysis. Salmon were returned to the same tanks to experience the next two-week acclimation and two-week experiment. At the end of third sub-trial (1.C, 2.C and 3.C) for salmon from the same sourcing batch, salmon were euthanised (60 mg $L^{-1}$, AQUI-S®) after faecal collection.

PREPRINT

Feeds were delivered by belt feeders to achieve satiation throughout the experiment. Water quality was recorded and maintained daily throughout the experiment (temperature, 14.94 ± 0.02 °C; dissolved oxygen, 86.68 ± 0.22%; pH, 6.96 ± 0.01; $NH_3$-N, 0.31 ± 0.02 ppm; $NO_2$, 0.06 ± 0.01 ppm; $NO_3$, 73.41 ± 2.22 ppm; $Cl_2$, 0.02 ± 0.00 ppm).

#### Mineral composition analysis

Feed, ingredient and faecal samples were freeze dried before mineral composition analysis. Mineral composition was determined at CSIRO (Commonwealth Scientific and Industrial Research Organisation), Adelaide following nitric acid ($HNO_3$) digestion using Inductively Coupled Plasma Mass Spectrometry (MS) for yttrium (Y). During mineral analysis, due to the complex and variable matrix composition in the feeds, ingredients and faeces, it was challenging to source the certified reference materials (CRMs) for all of these media. Thus, CRMs that were commonly used in fish mineral analysis (dogfish liver CRM (DOLT-5) and fish protein CRM (DORM-4)) were applied to verify the precision and accuracy of the analysis.

#### Apparent digestibility coefficient (ADC) calculations

The apparent digestibility coefficient (ADC) for an experimental complete feed was determined as:

$$ADC_{feed} = 1 - \left(\frac{[Y]_{feed} \times [N]_{faeces}}{[Y]_{faeces} \times [N]_{feed}}\right)$$

where $ADC_{feed}$ is the apparent digestibility of the nutrient (total lipid, TL, and crude protein, CP) in the complete feed (%); [Y] is the concentration of the digestibility marker in the complete feed and faeces as yttrium ($mg\ kg^{-1}$); and $[N]_{faeces}$ and $[N]_{feed}$ are the concentration of nutrient in the complete feed and faeces ($mg\ kg^{-1}$), respectively [3,4]. The apparent digestibility coefficient (ADC) for an experimental individual ingredient was determined as:

$$ADC_{ingr} = ADC_{test} + \left(\frac{(ADC_{test} - ADC_{ref}) \times 0.7[N]_{ref}}{0.3[N]_{ingr}}\right)$$

Where $ADC_{ingr}$ is the apparent digestibility of the nutrient in the individual ingredient; $ADC_{test}$ and $ADC_{ref}$ are the apparent digestibility of the nutrient in the experimental complete test feeds and reference feeds (%); $[N]_{ref}$ is the concentration of nutrient in the complete reference feed ($mg\ kg^{-1}$); $[N]_{ingr}$ is the concentration of nutrient in individual test ingredient ($mg\ kg^{-1}$) [5].

### Modelled feed formulation

The three isoenergetic feeds used for the main analysis were formulated using mean ingredient digestibility values (Supplementary Table 2). Ingredients not tested in this study used literature-sourced digestibility coefficients. Where minimum and maximum digestibility values were not available in the literature, values of 0.95 and 1.05 × mean were used.

PREPRINT

Supplementary Table 2: Details of ingredients used in the model feeds in this analysis. Composition values (CP=crude protein, TL=total lipid, TC=carbohydrate) are % dry weight. Apparent digestibility coefficient values of protein (ADN), lipid (ADL) and carbohydrate (ADC) are reported as %. Samples refers to the number of sources for CP, ADN, TL and ADL testing; reps are the number of usable replicates from triplicate testing of each source. Ingredients marked with * did not have enough usable replicates for lipid analysis, so literature values were used.

| | Protein | | | | | Lipid | | | | | Carbohydrate | | | |
|---|---|---|---|---|---|---|---|---|---|---|---|---|---|---|
| Ingredients tested in this study | CP | ADN Mean | ADN Min | ADN Max | Samples (reps) | TL | ADL Mean | ADL Min | ADL Max | Samples (reps) | TC | ADC Mean | ADC Min | ADC Max |
| Black soldier fly meal | 56.8 | 86.3 | 71.9 | 93.6 | 2 (6) | 22.4 | 95.6 | 94.7 | 94.7 | 2 (3) | 18.2 | 41 | 39 | 40.9 |
| Canola meal | 32.7 | 91.1 | 88.8 | 93.1 | 1 (3) | 5.3 | 94.3 | 92.0 | 92.0 | 1 (2) | 54.4 | 68.6 | 65.2 | 68.4 |
| Feather meal | 84.3 | 86.9 | 75.8 | 94.7 | 13 (50) | 6.8 | 93.7 | 87.3 | 87.3 | 13 (38) | 7 | 78 | 74.1 | 77.8 |
| Fishmeal (forage) | 75.4 | 90.7 | 87.5 | 93.6 | 4 (12) | 11 | 95.7 | 89.9 | 89.9 | 4 (9) | 0 | 83.3 | 74.5 | 92.6 |
| Insect meal | 58.4 | 88.5 | 84.9 | 93.6 | 4 (12) | 17.9 | 94.7 | 91.5 | 97.4 | 4 (9) | 10.7 | 41.0 | 39.0 | 40.9 |
| Krill meal | 55.1 | 87.8 | 86.9 | 88.6 | 1 (3) | 5.3 | 95.1 | 93.9 | 95.7 | 1 (3) | 32 | 59.4 | 52.9 | 65.9 |
| Meat and bone meal | 53.8 | 83.0 | 72.5 | 91.9 | 6 (18) | 5.3 | 93.2 | 86.6 | 96.8 | 6 (12) | 33.3 | 68.7 | 65.3 | 68.5 |
| Meat meal | 56.2 | 81.2 | 70.0 | 93.3 | 9 (27) | 5.3 | 95.5 | 90.2 | 98.8 | 9 (17) | 30.9 | 68.7 | 65.3 | 68.5 |
| Ovine meal | 62.2 | 78.6 | 71.2 | 84.2 | 3 (9) | 5.3 | 93.3 | 91.1 | 95.0 | 3 (5) | 24.9 | 68.9 | 65.5 | 68.7 |
| Poultry meal | 72.3 | 86.6 | 79.7 | 93.4 | 7 (21) | 5.3 | 94.9 | 90.1 | 98.3 | 7 (15) | 14.8 | 68.9 | 65.5 | 68.7 |
| Poultry protein concentrate | 81.9 | 88.4 | 87.7 | 88.8 | 1 (3) | 5.3 | 96.6 | 94.9 | 98.5 | 1 (3) | 5.2 | 88 | 83.6 | 87.8 |
| Single-cell protein | 75.9 | 94.1 | 92.9 | 95.0 | 1 (3) | 5.3 | 97.0 | 96.8 | 97.2 | 1 (3) | 11.2 | 68 | 64.6 | 67.8 |
| Soybean meal | 65.3 | 89.4 | 88.8 | 90.0 | 1 (3) | 2.0 | 95.8 | 93.2 | 97.7 | 1 (3) | 25.7 | 82 | 77.9 | 81.8 |
| Soy protein concentrate | 66.2 | 87.6 | 82.1 | 92.7 | 2 (6) | 5.3 | 95.2 | 90.4 | 99.9 | * | 20.9 | 87.5 | 83.1 | 87.3 |
| Other ingredients | | | | | | | | | | | | | | |
| Algal oil | 0 | | | | | 100 | 95.2 | 90.4 | 99.9 | | 0 | | | |
| Canola oil | 0 | | | | | 100 | 95.2 | 90.4 | 99.9 | | 0 | | | |
| Fishmeal (trimmings) | 70.6 | 87.7 | 83.1 | 91.7 | | 9.9 | 95.7 | 89.9 | 99.2 | | 1.1 | 81.7 | 71.8 | 91.6 |
| Fish oil (forage) | 0 | | | | | 100 | 95.7 | 89.9 | 99.2 | | 0 | | | |
| Fish oil (trimmings) | 0 | | | | | 100 | 95.7 | 89.9 | 99.2 | | 0 | | | |
| Guar meal | 42.0 | 63.0 | 59.9 | 62.8 | | 5.3 | 95.2 | 90.4 | 99.9 | | 46.9 | 71 | 67.5 | 70.8 |
| Haemoglobin powder | 93.0 | 62.2 | 59.1 | 62.0 | | 7.0 | 95.2 | 90.4 | 99.9 | | 0 | | | |
| Lupin meal, dehulled | 41.8 | 89.1 | 87.9 | 90.1 | | 14.0 | 95.2 | 90.4 | 99.9 | | 41.1 | 79.8 | 77.4 | 81.2 |
| Pea protein concentrate | 84.0 | 88.0 | 83.6 | 87.8 | | 5.0 | 95.2 | 90.4 | 99.9 | | 7 | 77 | 73.2 | 76.8 |
| Poultry oil | 0 | | | | | 100 | 96.6 | 94.9 | 98.5 | | 0 | | | |
| Wheat | 13.0 | 90.0 | 85.5 | 89.8 | | 2.0 | 95.2 | 90.4 | 99.9 | | 83 | 80 | 76 | 79.8 |
| Wheat gluten | 76.6 | 89.0 | 84.6 | 88.8 | | 7.4 | 95.2 | 90.4 | 99.9 | | 15.3 | 75 | 71.3 | 74.8 |
| Amino acids | 100 | 100 | 100 | 100 | | 0 | 0 | 0 | 0 | | | | | |

PREPRINT

### Supplementary model results

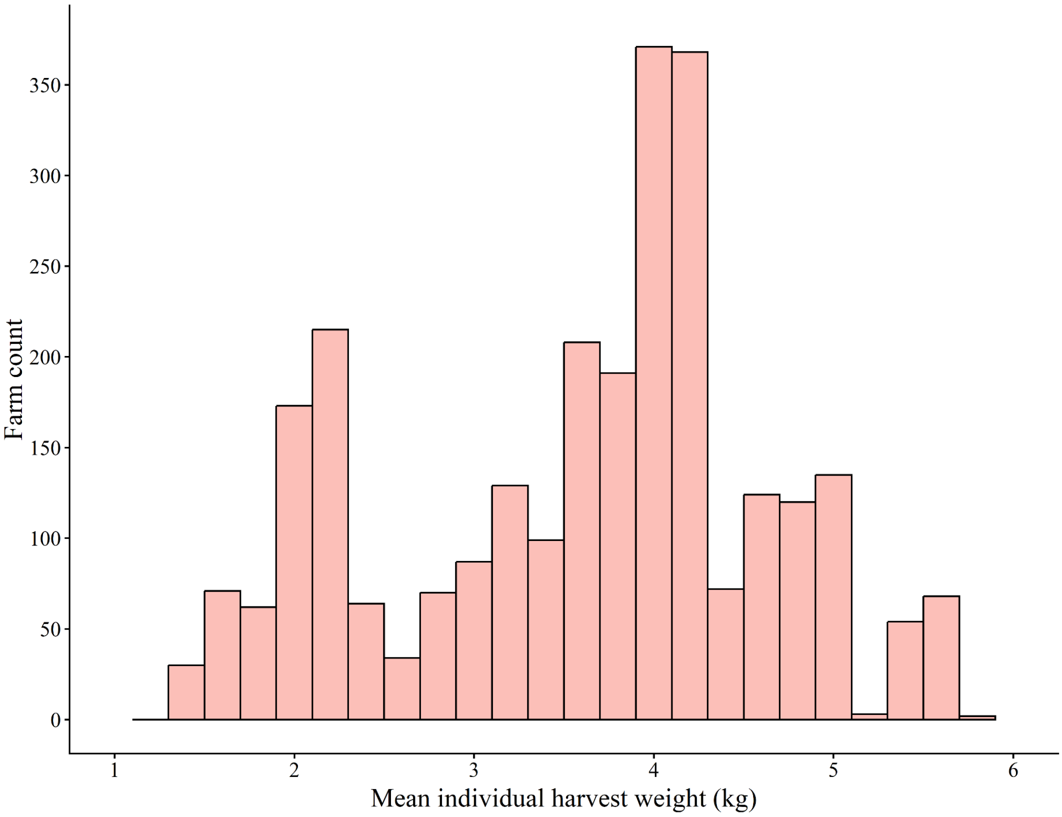


Supplementary Figure 1: Frequency distribution of mean harvest weights used to create the population time series for each farm, as predicted by the fish growth model when farms were fed the plant-dominant feed at mean digestibility.

PREP[illegible]

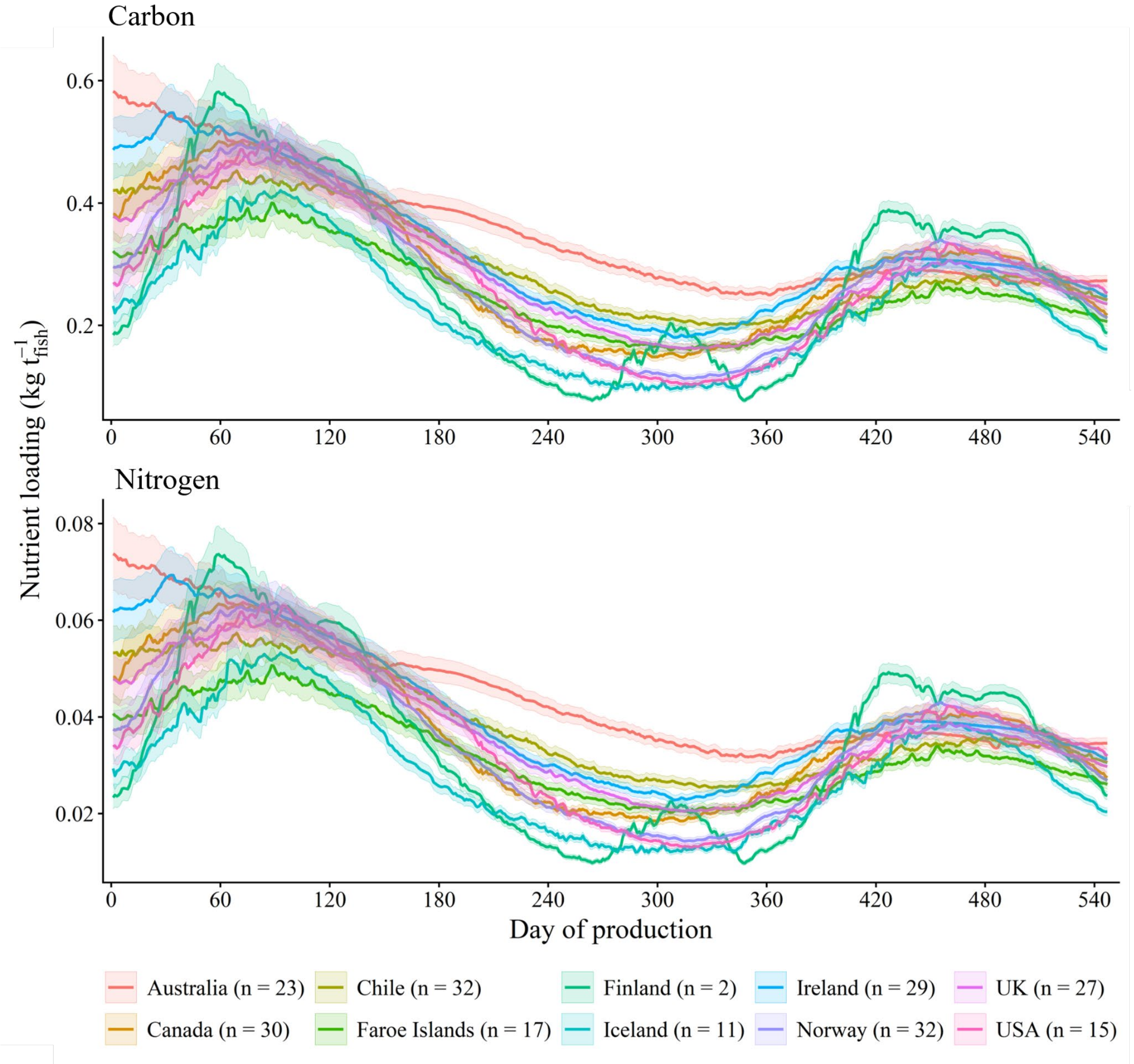



Supplementary Figure 2: Daily mean ±SD nutrient loading (excreted faeces + uneaten feed) throughout the production cycle at all farms in each country. Loading is shown by day of production, where day 0 is the $1^{st}$ of May (DOY 121) in the northern hemisphere and the $1^{st}$ of October (DOY 274) in the southern hemisphere.

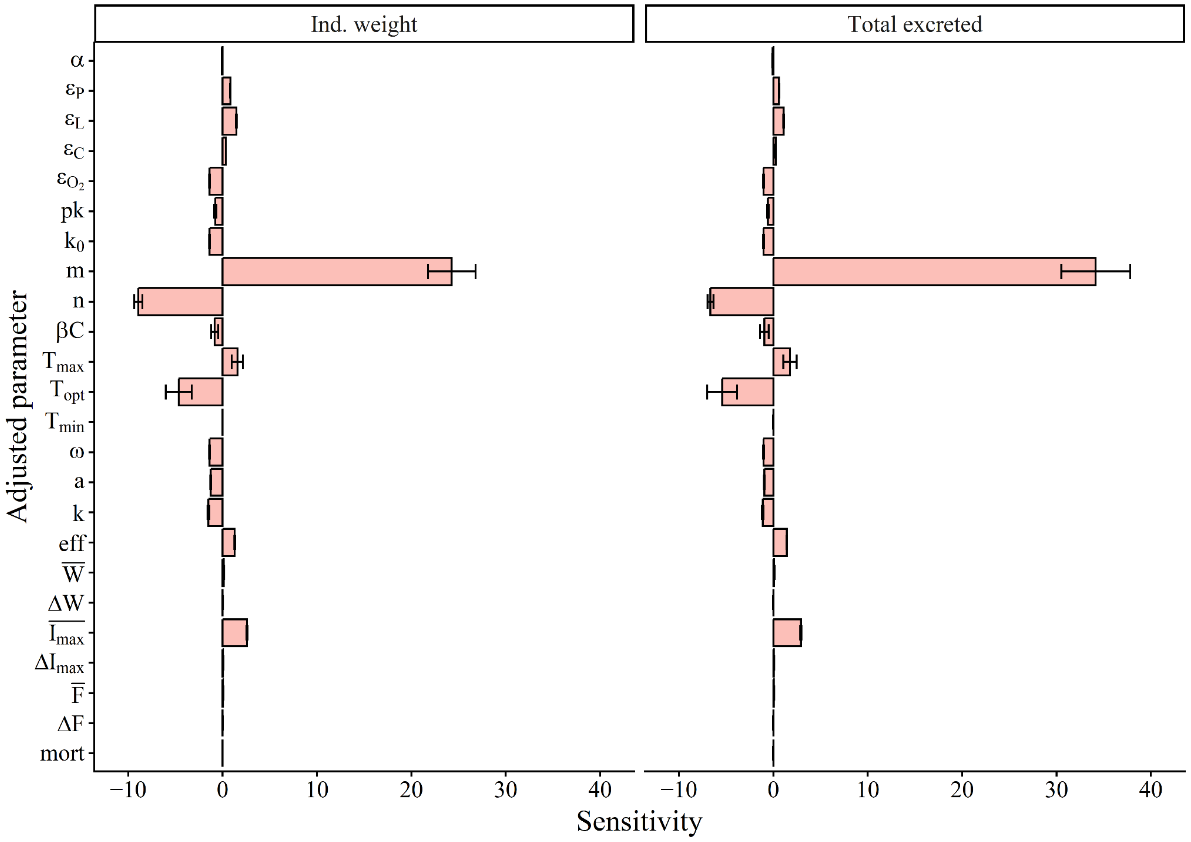


Supplementary Figure 3: Response of modelled individual fish weight (left) and total farm excretion (right) across a full production period to a 10% increase in each model parameter. Bars show mean values across farms, error bars show standard deviation between farms. Sensitivity runs were conducted on a single representative fish (initialised with mean values for $W$ and $I_{max}$).

PREPR[illegible]

Supplementary Table 3: Nested ANOVA comparison results and AIC scores for allometric models ($y = ax^b + c$) fitted to farm-level per-biomass carbon ($C$) and nitrogen ($N$) pressures. Parameters allowed to vary by feed × digestibility group are marked in the model equation with {grp}. Models with the lowest AIC score (bold) had their exponent ($b$) values chosen for subsequent mixed-effects models and their $a$ and $c$ coefficients reported in Table 1.

| Model | Equation | Comparison | df | F-value | p | AIC |
| --- | --- | --- | --- | --- | --- | --- |
| $C_{null}$ | $C = ax^b + c$ | | | | | 217933.9 |
| $C_c$ | $C = ax^b + c_{\{grp\}}$ | $C_{null}$ | 8 | 433217.76 | <0.001 | 95451.9 |
| $C_{cb}$ | $C = ax^{b_{\{grp\}}} + c_{\{grp\}}$ | $C_c$ | 8 | 3415.87 | <0.001 | 77046.5 |
| $C_{ca}$ | $C = a_{\{grp\}}x^b + c_{\{grp\}}$ | $C_c$ | 8 | 3435.41 | <0.001 | **76972.3** |
| $C_{full}$ | $C = a_{\{grp\}}x^{b_{\{grp\}}} + c_{\{grp\}}$ | $C_{cb}$ | 8 | 10.23 | <0.001 | 76980.7 |
| | | $C_{ca}$ | 8 | 0.94 | 0.48 | 76980.7 |
| $N_{null}$ | $C = ax^b + c$ | | | | | 117610.5 |
| $N_c$ | $C = ax^b + c_{\{grp\}}$ | $N_{null}$ | 8 | 467777.56 | <0.001 | −6758.1 |
| $N_{cb}$ | $C = ax^{b_{\{grp\}}} + c_{\{grp\}}$ | $N_c$ | 8 | 4055.68 | <0.001 | −27484.7 |
| $N_{ca}$ | $C = a_{\{grp\}}x^b + c_{\{grp\}}$ | $N_c$ | 8 | 4075.91 | <0.001 | **−27554.7** |
| $N_{full}$ | $C = a_{\{grp\}}x^{b_{\{grp\}}} + c_{\{grp\}}$ | $N_{cb}$ | 8 | 9.58 | <0.001 | −27545.3 |
| | | $N_{ca}$ | 8 | 0.83 | 0.58 | −27545.3 |

Supplementary Table 4: Results of the variance partitioning for per-biomass nutrient loading using a mixed-effects model. Temperature is a co-variate of farm ID, so the between-farm residual refers to variance between farms not already explained by temperature. Marginal $R^2$ (fixed) = 0.997 for both models, conditional $R^2$ (fixed + random) = 0.999.

| Carbon | | Variance | % of total |
| --- | --- | --- | --- |
| Fixed effects | Feed | $1.53 \times 10^{-5}$ | 3.8 |
| | Digestibility | $3.72 \times 10^{-4}$ | 91.6 |
| | Feed × digestibility | $5.63 \times 10^{-7}$ | 0.1 |
| | Temperature | $1.71 \times 10^{-5}$ | 4.2 |
| Random effects | Farm ID (between-farm residual) | $1.08 \times 10^{-6}$ | 0.3 |
| | Fish (within-farm residual) | $2.19 \times 10^{-7}$ | 0.1 |
| Nitrogen | | | |
| Fixed effects | Feed | $9.68 \times 10^{-7}$ | 13.7 |
| | Digestibility | $5.31 \times 10^{-6}$ | 75.0 |
| | Feed × digestibility | $4.54 \times 10^{-7}$ | 6.4 |
| | Temperature | $3.26 \times 10^{-7}$ | 4.6 |
| Random effects | Farm ID (between-farm residual) | $1.50 \times 10^{-8}$ | 0.2 |
| | Fish (within-farm residual) | $4.12 \times 10^{-9}$ | 0.1 |

PREPRINT


PREPRINT
